# Sulfation Alters Cellular Uptake and Estrogenic Activity of the Foodborne Mycotoxin Alternariol

**DOI:** 10.64898/2026.12.23.776355

**Authors:** Eszter Borsos, Nick Hetzschold, Dino Grgic, Doris Marko, Elisabeth Varga

## Abstract

Alternariol (AOH), a foodborne *Alternaria* mycotoxin, is known to exhibit estrogenic effects *in vitro*, but the impact of phase II metabolism on its endocrine potential remains unclear. Here, we investigated AOH sulfation and assessed how this metabolic conversion affects the estrogen receptor signaling using the hepatoblastoma cell line HepG2 and the endometrial adenocarcinoma cell line Ishikawa. Estrogenicity of AOH and alternariol-3-*O*-sulfate (AOH-3-S) was assessed through the induction of alkaline phosphatase (AlP) in Ishikawa cells. AOH and related sulfates in HepG2 cell supernatants, as well as Ishikawa cell supernatants and lysates, were measured via LC-MS/MS.

HepG2 cells extensively metabolized AOH into two sulfate conjugates, identified as AOH-3-S and a second sulfate isomer, while Ishikawa cells generated the same metabolites to a lesser extent, confirming sulfation as a major metabolic pathway of AOH in both models. In Ishikawa cells, AOH induced AlP activity in the low micromolar range consistent with the literature, whereas AOH-3-S (≤50 µM) showed neither estrogenic nor anti-estrogenic effects in the same experimental setup. In Ishikawa cells, LC-MS/MS measurements revealed intracellular accumulation of AOH but minimal intracellular levels of AOH-3-S, which remained predominant extracellularly, indicating limited cellular uptake of the sulfate.

Together, these data indicate that sulfation can attenuate the endocrine-disrupting potential of AOH in this model, primarily by limiting intracellular availability. The findings underscore the need to integrate toxicokinetic information, such as cellular uptake and intracellular concentration, with toxicodynamic endpoints when evaluating phase II metabolites and provide mechanistic insight into how metabolism alters the toxicity of phenolic xenoestrogens.

## 1. Introduction

*Alternaria* is a mycotoxigenic genus of black molds whose species can adapt to a wide range of environmental conditions, including varying temperatures and relative humidity levels. Consequently, these microscopic fungi can infest crops in the field and during postharvest storage, even under refrigerated conditions (Mao *et al*. 2023). As a result, their toxic secondary metabolites – *Alternaria* toxins – are frequently detected in a wide variety of food and feed commodities, such as fruits, juices, cereals, animal feed, and oils (Zhang *et al*. 2025).

Among the structurally diverse group of *Alternaria* toxins, the dibenzo-α-pyrone alternariol (AOH, Figure S1) is the most extensively studied, known to exert cytotoxic, genotoxic, mutagenic, immunomodulatory, and endocrine disruptive effects *in vitro* (Louro *et al*. 2024; Zhang *et al*. 2025). Despite its toxicological potential and frequent occurrence in a wide range of food commodities, AOH is still considered an emerging mycotoxin, and no maximum levels have yet been established in food or feed for this mycotoxin. This regulatory gap primarily reflects the limited toxicological evidence available, particularly regarding long-term toxicity, mechanisms of action, toxicokinetics, and comprehensive *in vivo* studies (Louro *et al*. 2024; Sdogati *et al*. 2026).

To better understand the toxicokinetic behavior of AOH and address current knowledge gaps, it is valuable to review the available evidence on its metabolism. In mammalian *in vitro* models and the few available animal studies, AOH undergoes extensive metabolism, including phase I functionalization and phase II conjugation reactions, particularly glucuronidation, methylation, and sulfation.

Monohydroxylation of AOH was reported in the blood and urine of NMRI mice after oral administration of 2000 mg/kg body weight (bw) AOH (Schuchardt *et al*. 2014), in the urine of pigs following a single intravenous bolus dose of 2 mg/kg AOH (den Hollander *et al*. 2025), and in the feces of Sprague Dawley rats 24 h after receiving a complex *Alternaria* culture extract containing 35 µg/kg bw AOH (Puntscher *et al*. 2019). Hydroxylation at positions 2, 4, 8, and 10 was also observed *in vitro* in precision-cut rat liver slices, as well as rat, human, and porcine liver microsomes treated with AOH (Pfeiffer *et al*. 2007b; Burkhardt *et al*. 2011). The formation of hydroxylated AOH metabolites containing a catechol (1,2-dihydroxybenzene) moiety raised the possibility of phase I metabolic activation of the parent compound. Indeed, the incubation of the human esophageal squamous cell carcinoma cell line KYSE510 with 4-hydroxy-AOH (4-OH-AOH) led to elevated intracellular reactive oxygen species (ROS) levels, but this was not accompanied by increased nuclear factor erythroid 2-related factor 2 (Nrf2)-mediated transcriptional activity. Furthermore, 4-OH-AOH induced fewer DNA strand breaks than the parent compound, suggesting that this hydroxylated metabolite displays a lower toxic potential under the conditions investigated. Plausible explanations for the comparatively low toxic potential observed for 4-OH-its reduced cellular uptake and its subsequent O-methylation catalyzed by catechol-O-methyltransferase (COMT), which may limit its redox activity (Tiessen *et al*. 2017). COMT-mediated methylation was observed not only in KYSE510 cells but also in precision-cut liver slices of male Sprague Dawley rats following incubation with 50 µM AOH for 24 h (Burkhardt *et al*. 2011), demonstrating that oxidative AOH metabolites may undergo subsequent phase II biotransformation, potentially limiting the redox activity of catechol-containing metabolites. In addition to methylation, glucuronidation and sulfation of hydroxylated AOH metabolites were also observed in rat liver slices (Burkhardt *et al*. 2011).

Given the presence of three hydroxy groups in the structure of AOH, the parent compound itself is prone to direct conjugation without prior functionalization. Accordingly, AOH glucuronidation was observed in uridine diphosphate glucuronic acid (UDPGA)-fortified hepatic and intestinal microsomes of rats, humans, and pigs, (Pfeiffer *et al*. 2009), as well as in Caco-2 cells (Burkhardt *et al*. 2009; Appel (Kohn) *et al*. 2021) and in the urine of pigs following intravenous administration of AOH (den Hollander *et al*. 2025). As AOH is a substrate of multiple human recombinant uridine diphosphate glucuronosyltransferase (UGT) isoforms, it is plausible to expect that this conjugation reaction takes place in several hepatic and extrahepatic tissues (Pfeiffer *et al*. 2009). Given the extensive formation of AOH-glucuronides, their contribution to the overall toxicological profile of AOH has also been studied. Following incubation with 5-25 µM AOH for 24 h, DNA strand breaks were observed only in the metabolically less active HepG2 cells, but not in HT-29 cells (Pfeiffer *et al*. 2007a). This distinct toxicological observation was linked to differences in glucuronide conjugation efficiency, supporting the hypothesis that glucuronidation of AOH may contribute to its detoxification with respect to this endpoint.

Sulfation represents an additional relevant conjugation pathway of AOH, as the formation of AOH-sulfate conjugates have been described in differentiated Caco-2 cells (Burkhardt *et al*. 2009; Appel (Kohn) *et al*. 2021), in the plasma and urine of Sprague Dawley rats (Puntscher *et al*., 2019), and in the urine of pigs after the intravenous administration of AOH (den Hollander *et al*. 2025). In addition to mammalian metabolism, AOH-3-S has also been identified as a fungal metabolite of AOH, possibly occurring in infested foodstuffs as a so-called masked mycotoxin (Soukup *et al*. 2016). This phenomenon is concerning considering that in analytical screening methods, masked mycotoxins are often overlooked, although they may release the parent compounds during digestion or metabolism (Berthiller *et al*. 2013). In addition, the toxicological properties of AOH-sulfates are not yet elucidated. An in silico study predicted the binding affinity of alternariol-3-O-sulfate (AOH-3-S) to estrogen receptor α (ERα), but not estrogen receptor β (ERβ), to be comparable to that of the parent compound, which is a known xenoestrogen (Dellafiora *et al*. 2018). This finding raises the question of whether sulfation of AOH can be considered a detoxification pathway with respect to endocrine activity.

To address this question, we investigated whether AOH undergoes sulfate conjugation in a selected hepatic (HepG2) and extrahepatic, hormone-responsive (Ishikawa) cell lines. After further substantiating the relevance of this metabolic pathway by demonstrating the formation of AOH sulfate conjugates in selected cell models, we aimed to test the predicted estrogenic potential of AOH-3-S *in vitro* using the alkaline phosphatase (AlP) assay and investigated the cellular uptake of the parent toxin and metabolite to place our findings into a more biologically relevant context. The acquired dataset will complement the currently available knowledge on the formation and toxicity of AOH metabolites.

## 2. Materials and Methods

### 2.1 Chemicals

Minimal Essential Medium (MEM), Dulbecco’s Modified Eagle Medium/F-12 (DMEM/F-12) without phenol red, Roswell Park Memorial Institute (RPMI) 1640 medium with L-glutamine, fetal bovine serum (FBS), charcoal-stripped FBS (CD-FBS), L-glutamine, trypsin, and penicillin– streptomycin (P/S) were purchased from Gibco® (Life Technologies Limited, Paisley, UK). Diethanolamine, fulvestrant, 17β-estradiol (E2), 4-nitrophenylphosphate, and MgCl_2_ were purchased from Sigma-Aldrich (Merck GmbH, Darmstadt, Germany). Carl Roth GmbH & Co. KG (Karlsruhe, Germany) supplied dimethyl sulfoxide (DMSO), Triton-X® 100, as well as NaCl, KCl, Na_2_HPO_4_⍰× ⍰2 H_2_O and KH_2_PO_4_ for the preparation of phosphate-buffered saline (PBS). Cell culture consumables were purchased from Sarstedt AG & Co. KG (Nümbrecht, Germany).

HepG2 incubations were performed with AOH (96%) isolated from *Alternaria* sp. from Sigma-Aldrich (Merck GmbH, Darmstadt, Germany), whereas Ishikawa cells were treated with AOH (>99.5%) from Szabo-Scandic (Vienna, Austria). The bicinchoninic acid (BCA) assay kit and the corresponding albumin standard were purchased from Thermo Fisher Scientific (Waltham, MA, USA). The CellTiter-Blue® cell viability assay kit was obtained from Promega Corporation (Madison, WI, USA). Glycerol, sodium dodecyl sulfate (SDS), and Tris-HCl were purchased from Carl Roth GmbH + Co. KG (Karlsruhe, Germany).

For the sample preparation and subsequent analysis with liquid chromatography coupled to mass spectrometry (LC-MS/MS), CHROMASOLV^TM^ LC–MS-grade acetonitrile (ACN) and methanol (MeOH) were obtained from Honeywell Riedel-de Haën™ (Seelze, Germany). HiPerSolv CHROMANORM™ LC–MS-grade water was supplied by VWR International (Radnor, PA, USA). BioUltra ammonium hydroxide and acetate solutions were obtained from Sigma-Aldrich (Merck GmbH, Darmstadt, Germany). A certified analytical standard of AOH was sourced from Romer Labs Diagnostic GmbH (Tulln, Austria), whereas AOH-3-S ammonium salt (99.1%) was acquired from ASCA GmbH (Berlin, Germany). Before AOH-3-S became commercially available, synthesized AOH-3-S was kindly provided by the Institute of Applied Synthetic Chemistry (Vienna University of Technology (TU Wien), Vienna, Austria (Mikula *et al*. 2013).

### 2.2. Cell culture

The human hepatocarcinoma cell line HepG2 was selected as a liver model due to its widespread application in xenobiotic metabolism studies and was acquired from the Leibniz Institute German Collection of Microorganisms and Cell Cultures (DMSZ, Braunschweig, Germany). Cell stocks were stored at −80 °C or in liquid nitrogen storage containers and were taken into culture at least two weeks prior to experiments. Cultivation took place in RPMI 1640 medium supplemented with 10% FBS and 1% P/S, corresponding to 100 U/mL penicillin and 100 µg/mL streptomycin. Cells were grown in sterile incubators under humidified conditions (37 °C, 5% CO_2_, 95% humidity). Splitting was performed twice a week at a confluence of approximately 80%. Cell passage numbers used for incubation experiments ranged from 13-21.

The human endometrial adenocarcinoma cell line Ishikawa was chosen as a model of estrogen-responsive tissue as it expresses both major estrogen receptor isoforms, ERα and ERβ, and was obtained from the European Collection of Authenticated Cell Cultures (No. 99040201; UK Health Security Agency, Salisbury, UK). Ishikawa cells were maintained under the same incubation conditions as HepG2 cells unless stated otherwise. Their cultivation took place in MEM supplemented with 5% (*v/v*) FBS, 1% L-glutamine and 1% P/S, corresponding to 100 U/mL penicillin and 100 µg/mL streptomycin. Cells were subcultivated at approximately 70-80% confluence and used for experiments were at passage numbers 11-27. Before conducting the assays, the growth medium was replaced with the assay medium consisting of DMEM/F-12 supplemented with 5% CD-FBS and 1% P/S. CD-FBS was used to minimize interference from endogenous steroid hormones present in serum. For every investigation, at least three independent biological experiments (separate cell passages) were conducted, each with three technical replicates per condition.

### 2.3. Kinetic incubations of HepG2 cells

Approximately 6500 HepG2 cells/well were seeded in 96l1lwell plates and cultured for 72 h to reach about 80% confluence on the day of incubation. Assays were conducted in 100 µL medium per well, containing 10 µM AOH and a final DMSO concentration of 1%. After 4-18 h of incubation, 35 µL of the cell supernatant was mixed with 70 µL of ice-cold extraction solvent (ACN–MeOH, 1:1, *v/v*). Subsequent sample preparation for the LC-MS/MS analysis included protein precipitation (− 20 °C for at least 1 h), centrifugation (15 min, 18,000 × g, 4 °C), and further dilution of the obtained supernatant with MeOH-H_2_O (1:1, *v/v*). So-called t0 (time zero) samples were collected directly from the incubation medium without cell contact and processed analogously to the incubation samples. Evaporation controls with the same incubation mixture but in the absence of cells in the wells were included for selected incubation times to monitor potential changes in the toxin level due to solvent evaporation. Potential non-metabolism-related changes in toxin concentrations due to protein binding to serum components were assessed by including both serum-containing (+FBS) and serum-free (-FBS) incubations. Solvent control incubations were performed by substituting the toxin stock with DMSO in the incubation mixture. Due to the high number of conditions, two plates per biological replicate were needed. To detect possible baseline differences in the incubation medium, t0 samples were collected for both plates.

### 2.4 Kinetic incubations of Ishikawa cells

Ishikawa cells were seeded in assay medium at 15,000 cells/well in 96-well plates and cultured for 48 h to reach approx. 60-80% confluence at dosing. Incubation experiments were performed in 100 µL assay medium per well containing 10 µM AOH, yielding a final DMSO concentration of 1%. Due to the slower metabolic conversion expected in this non-hepatic cell line, an extended incubation window of 4-48 h was employed. After this period, 70 µL of ice-cold extraction solvent (ACN–MeOH, 1:1, *v/v*) was added to 70 µL of the cell supernatant. Subsequent sample preparation, as well as the evaporation and solvent-control incubations, and t0 (time zero) sampling, were performed as described for HepG2 cells (Section 2.3). Three technical replicates per independent biological experiment were conducted and pooled to one sample for analysis. Due to the longer exposure times, no serum-free incubation was performed to maintain cell viability and metabolic capacity. To ensure continuous sampling every 4 h over two days, two 96-well plates were used with a staggered start of incubation (plate 1: 16, 20, 24, 40, 44, and 48 h; plate 2: 4, 8, 12, 28, 32, and 36 h). To monitor baseline differences in the incubation medium, t0 samples were collected for both plates.

### 2.5. Incubation of Ishikawa cells for the alkaline phosphatase (AlP) and CellTiter-Blue® (CTB) assays

Ishikawa cells were seeded as described in Section 2.4, and subsequently incubated with 0.1, 1, 2, 4, 5, 6, and 8 µM AOH or 0.1, 0.5, 1, 10, and 50 µM AOH-3-S for 48 h in the absence (to assess estrogenic effects) or presence (to assess anti-estrogenic effects) of 1 nM E2. Solvent controls were performed by replacing the toxin stock with DMSO. E2 (1 nM) served as a positive control for estrogenic effects, and the estrogen receptor antagonist ICI 182780 (fulvestrant; 1 µM) served as a positive control for anti-estrogenicity. The final DMSO concentration of 1% was maintained in all conditions, and the assay medium was used for incubations.

### 2.6. Alkaline phosphatase (AlP) assay

After 48 h of incubation, the supernatant was removed, and the cells were washed three times with 100 µL of PBS per well. After the complete removal of PBS, the plate was kept at −80 °C for at least 20 min, ensuring cell lysis and the release of AlP. The plate was then thawed for five minutes at room temperature before 50 µL of AlP buffer (containing 5 mM 4-nitrophenylphosphate, 1 M diethanolamine, and 0.24 mM MgCl_2_; pH 9.8) was added in the dark to accommodate the light-sensitivity of 4-nitrophenylphosphate. After 5 min of incubation time at room temperature, the absorbance was measured at 405 nm every three minutes for one hour at 37 °C with a Synergy H1 plate reader (Biotek Instruments, Winooski, VT, USA). The software Gen5 from the same vendor was used for data acquisition. The AlP activity was calculated as the slope of the absorbance-time curve over the one-hour interval. Results were normalized to the solvent (1% DMSO) and positive control (1 nM E2), which were set to 0 and 100%, respectively.

### 2.7. CTB assay

As a positive control for cytotoxicity, a Triton X-100® solution (1% in assay medium) was used. After 48 h of incubation, the medium of the wells designated for positive control was replaced by the 1% Triton X-100® solution and incubated at 37 °C for 15 min. Subsequently, the cell supernatant was removed, and 100 µL of the CTB working solution (1:10 dilution of CTB reagent in the assay medium) was added to each well in the dark. After further 50 min of incubation, the plates were measured at an excitation wavelength of 560 nm and an emission wavelength of 590 nm using the software and plate reader described above (Section 2.6Alkaline phosphatase (AlP) assay). The obtained results were normalized to the solvent control.

### 2.8. Incubation of Ishikawa cells for the quantification of AOH and AOH-3-S in the cell supernatant and lysate

Ishikawa cells were seeded at 120,000 cells/well in 12-well plates and grown for 48 h to reach approximately 80% confluence at the time of incubation. Due to the limited availability of AOH-3-S, only a single incubation concentration was tested in this study. To obtain quantifiable amounts of the substance were measured in the cell lysate, a relatively high concentration of 10 µM was selected. To ensure comparability, the same concentration for AOH was chosen. Once the cell culture medium was removed, the cells were incubated with 10 µM AOH or AOH-3-S in 1 mL of assay medium per well with a final DMSO concentration of 1%. After 48 h of incubation, 600 µL of ice-cold extraction solvent (ACN–MeOH, 1:1, *v/v*) was added to 200 µL of the cell supernatant. The solvent control contained 1% DMSO in the absence of toxin stocks. The cell supernatant samples collected this way were prepared for LC-MS/MS quantification as described in Section 2.3.

Once the cell supernatants had been sampled, the remaining incubation medium was discarded. The cells were then washed twice using 1 mL of ice-cold PBS and 500 μL of quenching solution (ACN/MeOH/H_2_O; 4:4:2; pre-cooled to −20 °C) was added to the cells. The cells were removed using a cell scraper (size S; Sarstedt AG & Co. KG, Nümbrecht, Germany) and collected into previously labeled tubes. This step was repeated with 600 μL of quenching solution and the cell material was collected in the same corresponding tubes. The cells were then subjected to three consecutive freeze-thaw cycles including a 1-min vortexing, flash-freezing in liquid nitrogen, thawing, and ice-sonication bath for 10 min. The vessels were then left at −20 °C overnight. The next day, they were centrifuged (15 min, 18,000 × *g*, 4 °C) and the supernatant was transferred to another reaction tube. These tubes containing the supernatant were placed into the vacuum concentrator (10 mbar, 10 °C) for a minimum of 24 hours to fully dry, resulting in a visible white pellet at the bottom of the tube containing the soluble fraction of the samples, including AOH and AOH-3-S.

The remaining cell protein pellets were dissolved in 200 µL of an 80 mM Tris-HCl buffer (pH 6.3) containing 1 M glycerol and 150 mM SDS, and homogenized with an ultrasonic probe for 30 sec. They were then left overnight to allow the foam to disappear. The samples were subsequently diluted by mixing 100 μL of sample with 200 μL of water, and this solution was then used for quantification of the protein content via the BCA assay according to the manufacturer’s protocol (Thermo Fisher Scientific, Waltham, MA, USA). Finally, the dried supernatants were reconstituted in MeOH-H_2_O (1:1, *v/v*) at volumes normalized to the measured protein content and homogenized by vortexing.

### 2.9. LC-MS/MS measurement of AOH and its sulfates

LC-MS/MS measurements of the Ishikawa cell-based experiments were according to an already published method (Kowalska *et al*. 2026). To this end, an Agilent 1290 Infinity II high-performance liquid chromatography system (Agilent Technologies, Santa Clara, CA, USA) coupled to a Sciex QTrap 6500+ mass spectrometer (Sciex LLC, Marlborough, MA, USA) was used. It was equipped with an electrospray ionization (ESI) interface, which was operated in the negative-ion mode.

Chromatographic separation was attained with the Supelco Ascentis Express column (C18, 100 mm × 2.1 mm; 2.7 µm, Merck Group, Darmstadt, Germany) equipped with a Phenomenex SecurityGuard precolumn (C18, 2 mm; Phenomenex Inc., Torrance, CA, USA), maintained at 30 °C. Eluent B was MeOH, while eluent A was an aqueous ammonium acetate solution (5 mmol/L, pH 8.6 adjusted with 25% aqueous ammonia). For the first minute of the gradient elution, the eluent B content was kept at 10%. It was then raised linearly to 38% and 60% by 5.5 min and 7.0 min, respectively. Within the next 0.5 min, the MeOH content was increased to 100% and maintained for two additional minutes. Lastly, the column was re-equilibrated at the initial conditions, reaching an overall run time of 11.5 min at a flow rate of 0.4 mL/min.

Data analysis was performed using the software Skyline (version 25.1; MacCoss Lab, University of Washington, Seattle WA, USA). AOH and AOH-3-S were quantified against solvent-based external calibration standards. The second sulfate peak was quantified relative to AOH-3-S. The kinetic measurements of Ishikawa cell-based assays were performed before AOH-3-S was commercially available, therefore, it was quantified based on synthesized AOH-3-S. Analytes were measured in their deprotonated forms. Targeted data were acquired in multiple reaction monitoring (MRM) mode, with the measured transitions and the corresponding MS parameters summarized in the Supplementary Table S1.

The measurement of HepG2 samples was performed on a Dionex UltiMate 3000 ultra-high-performance liquid chromatography system (Dionex Softron GmbH, Germering, Germany) coupled to a TSQ Vantage triple-quadrupole mass spectrometer (Thermo Fisher Scientific, Waltham, MA, USA). Ionization took place in a heated ESI interface in the negative-ion mode. Measurements were carried according to a published procedure (Borsos *et al*. 2024). Eluents A and B, as well as the applied column and guard column were identical to those described above. Gradient elution started with 30% eluent B for the first minute. Subsequently, the eluent B content was linearly raised to 100% within 6.0 min. Thereafter, the column was washed with 100% eluent B for 1.5 min. In the end, the column was re-equilibrated at the initial conditions, reaching an overall run time of 10.0 min with a flow rate of 0.4 mL/min.

Data acquisition was performed using Thermo XCalibur software (version 4.0.27.42; Thermo Fisher Scientific, Waltham, MA, USA), while data evaluation took place with TraceFinder™ software from the same vendor. The quantification of AOH was performed according to the external calibration method described above. However, at the time of the measurement of the HepG2-samples, AOH-3-S was not yet commercially available, thus, the observed AOH-sulfate were quantified relative to the parent compound, corresponding to a first estimation rather than a reliable quantification.

### 2.10 Statistical analysis

OriginPro® 2025 (v. 10.2.0.188) software was used for statistical analyses and data plotting. Outliers were detected according to Nalimov. After testing for normality (Shapiro-Wilk), one-way analysis of variance (ANOVA), followed by Fisher’s least significant difference (LSD) posthoc test, was used to detect significant differences, with the following significance levels: n.s. → no significant difference; * → 0.01 < p < 0.05; ** → 0.001 < p < 0.01; and *** → p < 0.001.

## 3. Results

### 3.1. Kinetic incubations of HepG2 cells

The hepatic metabolism of AOH was assessed in HepG2 cells. A statistically significant decrease in the parent toxin level was observed as early as 4 h of incubation in the presence of FBS (*Figure 1*). Biotransformation resulted in two baseline-resolved sulfate peaks that increased over time: the peak eluting earlier was identified as AOH-3-S (Figure 1 and Figure S2), and the later-eluting peak is referred to as AOH-x-S. The solvent control showed no quantifiable AOH, indicating the absence of AOH impurities in the solvent and medium. The evaporation control exhibited no significant change in AOH concentration over 8-10 h, indicating that evaporative loss of the solvent was negligible (Figure S3).

**Figure 1:**
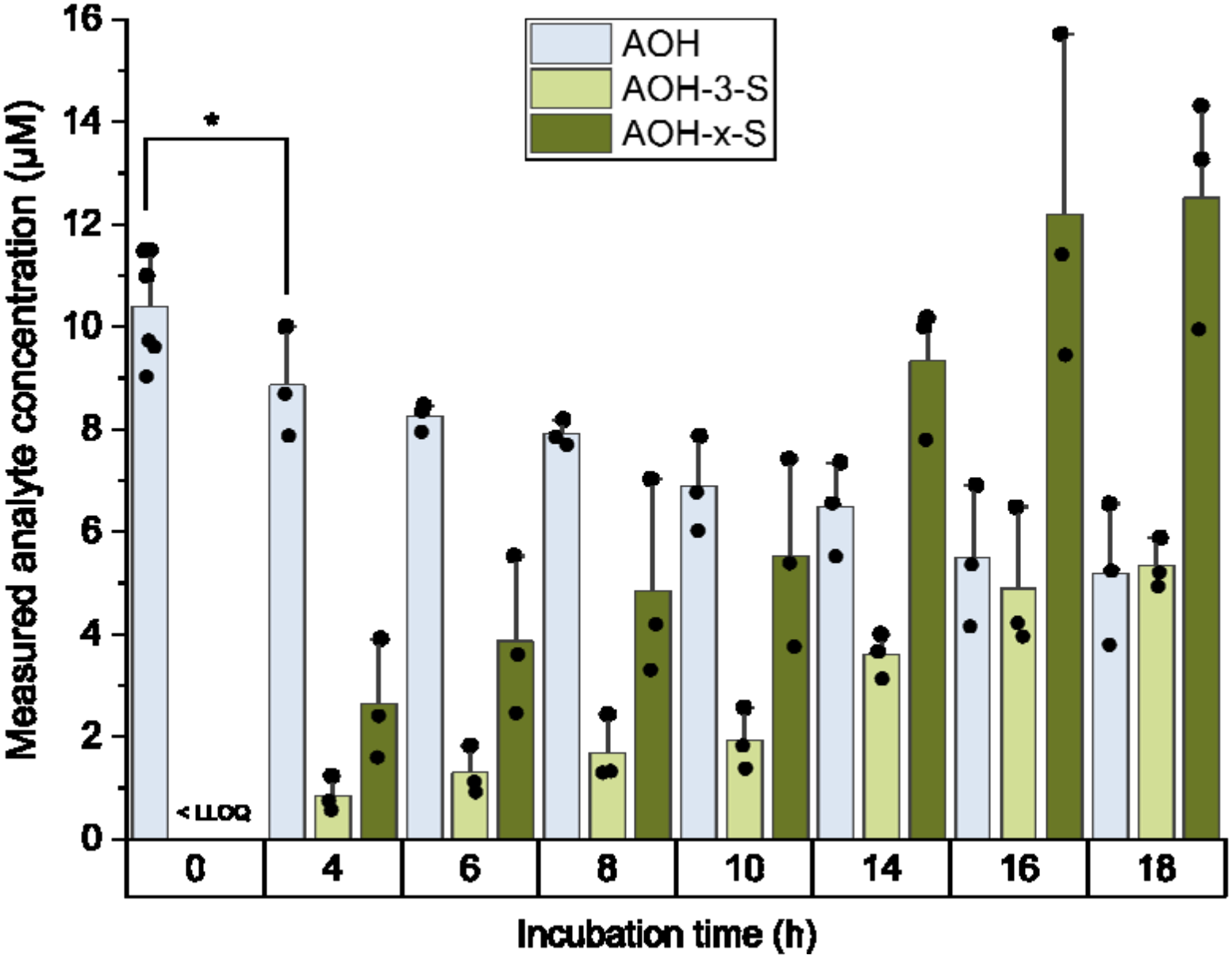
Time-dependent metabolism of 10 µM alternariol (AOH) in the human hepatocarcinoma cell line HepG2 in the presence of fetal bovine serum (FBS) in the incubation medium. Columns represent means ± SD of three independent biological experiments measured in the cell supernatant. Data points display the mean value of three technical replicates. After testing for normality, one-way ANOVA, followed by Fisher’s LSD posthoc test, was used to detect significant differences, where only the first significant decrease of the parent toxin is marked as follows: n.s. → no significant difference; * → 0.01 < p < 0.05; ** → 0.001 < p < 0.01; and *** → p < 0.001. LLOQ stands for lower limit of quantitation, which equals to 0.3 µg/L of AOH-sulfates (0.89 nM) in the measured sample. The unannotated alternariol-sulfate (AOH-x-S) was semi-quantified to the reference material of alternariol-3-O-sulfate (AOH-3-S) due to the lack of available standard.

Incubations were performed in both the presence (Figure 1) and absence (Figure S2) of FBS to assess potential losses due to serum binding. In FBS-containing medium, a significant decrease in AOH was detected at 4 h, whereas in FBS-free medium the decrease reached significance at 6 h. However, at matched time points there were no statistically significant differences in parent AOH levels between the serum-containing and serum-free experiments. For the metabolites, AOH-3-S concentrations were significantly different between the two conditions at 16 and 18 h, and AOH-x-S showed a significant difference at 18 h.

### 3.2 Kinetic incubations of Ishikawa cells

A possible metabolism of AOH in a hormone-sensitive cell culture model was investigated using Ishikawa cells. A significant decrease in the AOH concentration was observed after 4 h of incubation (Figure 2Figure 1). Consistent with the finding in HepG2 cells, two sulfate metabolites – AOH-3-S and AOH-x-S were detected and showed an increasing tendency over time. As expected, neither analyte was detected in the solvent control. Compared with the t_0_ sample, the evaporation control exhibited a slight trend toward lower AOH concentrations after 48 h, suggesting minor solvent loss due to evaporation even in the absence of cells. However, this decrease was not statistically significant (Figure S4).

**Figure 2:** Time-dependent metabolism of 10 µM alternariol (AOH) in Ishikawa cells. Columns represent means ± SD of three independent biological experiments measured in the cell supernatant. Data points display the value from a sample pooled from three technical replicates. Outliers identified by the Nalimov outlier test were excluded. After testing for normality, one-way ANOVA followed by Fisher’s LSD posthoc test, was used to detect significant differences, with only the first significant decrease in the parent toxin indicated: n.s. → no significant difference; * → 0.01 < p < 0.05; ** → 0.001 < p < 0.01; and *** → p < 0.001. Columns with values below the LLOQ (lower limit of quantitation, corresponding to 0.3 µg/L = 0.89 nM for AOH-3-S and AOH-x-S in the measured samples) are indicative values showcasing the increasing tendency, not quantitative results. The abbreviation “n.d.” stands for not detected. Please note that AOH is displayed on the left y-axis, whereas the metabolites are displayed on the right y-axis. The unannotated alternariol-sulfate (AOH-x-S) was semi-quantified to the reference material of alternariol-3-O-sulfate (AOH-3-S) due to the lack of available standard.

### 3.3. Estrogenicity and cytotoxicity of AOH and AOH-3-S

Before conducting experiments with AOH-3-S, the parent toxin AOH, which has been extensively characterized for its *in vitro* estrogenic activity, was tested over a concentration range of 0.1– 8 µM to validate the assay setup. Ishikawa cells showed a dose-dependent estrogenic response to AOH, which became significantly different from the culture medium control at concentrations of 4 µM and above after 48 h of incubation (Figure S5). The maximum AlP induction was observed at 6 µM AOH, corresponding to 97 ± 12% of the response induced by 1 nM E2. However, AlP induction decreased at 8 µM. To facilitate the reliable interpretation of these findings, cell viability was assessed in parallel. Consistent with the reduced AlP induction at the highest concentration, AOH exhibited cytotoxicity at concentrations above 5 µM (Figure S6).

Concentrations of 0.1–50 μM AOH-3-S did not induce estrogenic activity, with the exception of a minor effect (6 ± 6%) observed at 10 μM (Figure 3). When co-incubated with 1 nM E2 to assess potential anti-estrogenic effects, no such activity was detected. Because the dataset exhibited relatively high standard deviations, more than three biological replicates were performed; however, the complete dataset still demonstrated an absence of effect across the tested concentration range. Additionally, no decrease in cell viability was observed up to 50 μM AOH-3-S in the presence or absence of E2 in the CTB assay (Figure S7).

**Figure 3:** Estrogenic and anti-estrogenic effects of 0.1–50 µM alternariol-3-O-sulfate (AOHlZI3lZIS) after 48 h, with 1% dimethyl sulfoxide (DMSO) as the solvent control and 17β-estradiol (E2, 1 nM) as the positive control, defining 0% and 100% response, respectively. Results are depicted as means ± SD in bar form, with at least five biological replicates. Data points depict one biological replicate as the mean value of three technical replicates. Outliers identified by the Nalimov outlier test were excluded. After testing normality, one-way ANOVA followed by Fisher’s LSD posthoc test, was used to detect significant differences between the control and condition and indicated as follows: n.s. → no significant difference;* → 0.01 < p < 0.05; ** → 0.001 < p < 0.01; and *** → p < 0.001. For estrogenicity, significance was assessed against the solvent control, while for anti-estrogenicity, significance was assessed against 1 nM E2.

### 3.4. LC-MS/MS measurement of AOH and its sulfates in the supernatant and lysate of Ishikawa cells

The concentration of AOH and AOH-3-S was quantified using solvent-based external calibration standards, while AOH-x-S was semi-quantified against the AOH-3-S reference solution as a surrogate calibrant in the treatment medium, cell supernatant, and cell lysate of Ishikawa cells after 0 and 48 h of incubation (Figure 4 and S8). In the solvent control, only trace amounts of AOH were detected in the cell lysate at both time points (Figure 4).

**Figure 4:** Measured concentrations of alternariol (AOH) and its sulfates in the cell lysate of Ishikawa cells after the treatment with 1% dimethyl sulfoxide (DMSO; SC – solvent control), 10 μM AOH, 10 μM AOH-3-S, as well as the coincubation of 10 μM AOH-3-S and 1 nM E2 for 0 or 48 h. Each bar represents the average of three biological replicates; outliers were excluded with the Nalimov test. The unannotated alternariol-sulfate (AOH-x-S) was semi-quantified to the reference material of alternariol-3-O-sulfate (AOH-3-S) due to the lack of available standard. LLOQ stands for lower limit of quantitation, which equals to 0.3 µg/L of AOH-sulfates (0.89 nM) in the measured sample. The unannotated alternariol-sulfate (AOH-x-S) was semi-quantified to the reference material of alternariol-3-O-sulfate (AOH-3-S) due to the lack of available standard.

After exposure to 10 µM AOH for 48 h, the AOH concentration in the supernatant had decreased compared to the initial concentration, which was accompanied by the formation of AOH-3-S and AOH-x-S (Figure S8). In the corresponding cell lysates, AOH remained the predominant intracellular species at both time points, whereas only minor amounts of AOH-3-S and AOH-x-S were detected (Figure 4).

After the treatment with 10 µM of AOH-3-S, the supernatant was dominated by AOH-3-S at 0 h and remained so after 48 h, with only small AOH signals (Figure S8). The respective lysates likewise contained mainly AOH-3-S at both time points, accompanied at 48 h by low levels of AOH and AOH-x-S (Figure 4). Overall, really low levels of the AOH-related species could be observed within the cell lysate, pointing toward limited cellular uptake. The co-incubation of AOH-3-S with E2 produced supernatant profiles comparable to AOH-3-S alone at 0 and 48 h, with AOH-3-S as the main analyte (Figure S8). The corresponding lysates showed the same pattern, with AOH-3-S as the predominant intracellular species and only minor AOH and AOH-x-S at 48 h (Figure 4).

## 4. Discussion

The current study demonstrates that sulfation represents an important metabolic pathway of AOH in both hepatic and hormone-sensitive human cell models and provides evidence that this conjugation pathway significantly reduces its estrogenic activity. Although sulfation of AOH has previously been reported in *in vitro* and animal systems (Puntscher *et al*. 2019; Appel (Kohn) *et al*. 2021; den Hollander *et al*. 2025), and in fungi leading to the formation of masked mycotoxins (Soukup *et al*. 2016), the biological consequences of this metabolic conversion remained largely unexplored. The present work is combining two metabolic studies, the AlP assay to assess estrogenicity, and intracellular quantification of AOH-related compounds. It establishes a mechanistic link between phase II metabolism, cellular uptake, and endocrine activity.

The incubation of HepG2 cells with AOH led to a time-dependent concentration decrease of the parent compound, accompanied by the formation of two sulfate conjugates. One metabolite was identified as AOH-3-S using a reference material, whereas the identity of the second sulfate conjugate (AOH-x-S) remains to be elucidated. Due to the steric hindrance at the seventh position (Figure S1), the second peak could tentatively be assigned as AOH-9-S, although a co-elution of two sulfate metabolites cannot be excluded. The observed metabolic profile is consistent with the known enzyme expression of HepG2 cells. Although HepG2 cells exhibit lower cytochrome P450 (CYP450) activity than primary human hepatocytes, they retain considerable phase II metabolic capacity and express several sulfotransferases (SULTs), including SULT1A1, SULT1A3 and SULT2A1 (Hessel-Pras *et al*. 2019), supporting the obtained metabolic pattern in the present study.

Interestingly, Juan-García *et al*. (2015) previously investigated the metabolism of AOH in HepG2 cells primarily detecting amino acid conjugates as major metabolization products rather than sulfates. A likely explanation for this apparent discrepancy lies in the analytical approach. Whereas the present study employed LC-MS/MS in negative electrospray ionization mode, which provides high sensitivity for sulfate conjugates, Juan-García *et al*. analyzed samples in positive ionization mode, where sulfate metabolites generally exhibit substantially lower ionization efficiency. Furthermore, the time-dependent increase of the sulfates in the current study supports their assignment as main metabolites, while the previously reported amino-acid conjugates showed minimal temporal change under the applied conditions (Juan-García *et al*. 2015).

The influence of FBS on the AOH metabolism in HepG2 cells was also evaluated because AOH has previously been reported to bind bovine serum albumin (Fliszár-Nyúl *et al*. 2019). Although minor differences in sulfate concentrations became apparent during prolonged incubations, depletion of the parent compound was not significantly affected by serum supplementation. These findings indicate that serum binding exerts only a limited influence on the overall metabolic conversion of AOH under the applied experimental conditions, and the somewhat lower extent of metabolization in the absence of FBS is consistent with reports that serum withdrawal might compromise cell viability in hepatic models (Zhuge and Cederbaum 2006).

Similarly to HepG2 cells – though to a lesser extent – Ishikawa cells also converted AOH into AOH-3-S and AOH-x-S, demonstrating that sulfation is not restricted to hepatic tissue. This finding is particularly relevant because Ishikawa cells represent an estrogen-responsive model system in which endocrine-disrupting effects are commonly investigated. This is in line with the known expression of several SULTs in endometrial tissue, such as estrogen sulfotransferase (SULT1E1) and phenol sulfotransferase activities attributed to SULT1A family enzymes (Falany and Falany 1996). Notably, a recent finding of Grgic *et al*. reported that dietary isoflavones underwent sulfation in Ishikawa cells, further supporting the presence of functional SULT activity in this model (Grgic *et al*. 2026). Together, our observations supported by the literature not only accentuate the need for investigating the extrahepatic metabolism of xenobiotics but also suggest caution when interpreting the data of AlP assay results, as they often necessitate 48-h incubation periods with Ishikawa cells, potentially capturing a mixture of parent compound and metabolites rather than a single substance.

Before evaluating AOH-3-S, the estrogenic activity of the parent toxin was confirmed using the AlP assay. As expected, AOH induced a concentration-dependent estrogenic response in the low µM concentration range, which agrees well with numerous previous studies identifying AOH as a weak xenoestrogen (Lehmann *et al*. 2006). The reduction in AlP induction at the highest concentration (8 µM) correlated with decreased cell viability, indicating that cytotoxicity interferes with the estrogenic response at elevated AOH concentrations. In contrast, AOH-3-S failed to induce estrogenic activity with the exception of 10 µM, at which a small but significant increase was observed and likewise exhibited no anti-estrogenic effects in the presence of 17β-estradiol. These findings clearly demonstrate that sulfation markedly reduces the estrogenic potential of AOH in Ishikawa cells.

At first glance, these results appear inconsistent with the molecular docking study of Dellafiora *et al*. (2018) which predicted that AOH-3-S possesses an affinity for ERα comparable to that of the parent toxin. However, receptor docking is limited to the theoretical interaction between ligand and receptor once both molecules are present within the same compartment and does not consider membrane permeability, transporter-mediated uptake or intracellular bioavailability, all of which are prerequisites for receptor activation in intact cells. Therefore, LC-MS/MS analyses of culture supernatants and cell lysates were conducted providing a plausible explanation for the absence of estrogenic activity of AOH-3-S. Following direct exposure to AOH, the parent toxin readily accumulated within Ishikawa cells, whereas only comparatively small amounts of sulfate conjugates were detected intracellularly. In contrast, direct treatment with AOH-3-S resulted in only very low intracellular concentrations even though the metabolite remained the dominant species in the extracellular medium. Collectively, these findings strongly suggest that AOH-3-S exhibits limited intracellular availability in this model.

The reduced intracellular availability of AOH-3-S is consistent with the general physicochemical consequences of sulfation. Addition of a sulfate group substantially increases molecular polarity and introduces a negatively charged functional group at physiological pH, thereby greatly reducing passive diffusion across biological membranes (Evans 1996). As estrogen receptors are intracellular receptors, limited membrane permeability is expected to markedly reduce the probability of receptor activation, irrespective of intrinsic receptor affinity. However, it is important to note that sulfation does not universally abolish cellular uptake highlighting the need for the present study. Some sulfated metabolites of resveratrol, for example, have been shown to enter cells efficiently through transporter-mediated mechanisms involving members of the organic anion transporting polypeptide family, where intracellular desulfation can regenerate the parent compound (Riha *et al*. 2014). Therefore, the absence of intracellular accumulation observed for AOH-3-S should not be regarded as an inherent property of sulfate conjugates but rather as a consequence of either poor passive permeability or the lack of appropriate uptake transporters in Ishikawa cells. Whether other cell types with higher transporter expressions exhibit greater intracellular accumulation of AOH-3-S remains to be investigated.

Although low amounts of AOH and AOH-x-S were present within the cells after the exposure to AOH-3-S, their concentrations remained well below those observed after direct AOH treatment and are therefore unlikely to contribute substantially to estrogen receptor activation under the investigated conditions. Moreover, while docking predicted similar ERα affinity for AOH-3-S and AOH, it suggested lower affinity for ERβ (Dellafiora *et al*. 2018). However, experimental evidence shows that AOH preferentially activates ERβ (Lehmann *et al*. 2006), implying that substantially higher intracellular levels of AOH-3-S would be required to elicit estrogenic effects comparable to AOH.

Phase II metabolism has traditionally been regarded as a detoxification process because conjugation generally increases water solubility and facilitates excretion (Evans 1996). However, sulfation does not universally result in metabolic inactivation. In some cases, it may even lead to bioactivation, as reported for compounds such as safrole and 2-acetylaminofluorene in the context of genotoxicity (Gamage *et al*. 2006). Furthermore, sulfated metabolites may retain biological activity without further alteration, as demonstrated by the comparable estrogenicity of the 4′-sulfate metabolite of daidzein and its parent compound (Grgic *et al*. 2026). These examples highlight that the toxicological relevance of sulfate conjugates cannot be predicted solely based on their metabolic classification and requires experimental evaluation. The present study addressed this need and demonstrated that for AOH, sulfation reduces estrogen receptor-mediated activity of the parent compound under the investigated conditions, primarily due to limited intracellular availability of AOH-3-S.

## 5. Conclusion

To sum up, the present study offers valuable insights into how phase II metabolism, particularly sulfation, alters the estrogenicity of the foodborne mycotoxin AOH. In our assay setup, up to 50 µM AOH-3-S did not elicit detectable estrogenic activity in Ishikawa cells in the AlP assay, even though a prior in silico study predicted its capability of ERα binding. The combined metabolism, uptake, and estrogenicity data support the interpretation that sulfation can reduce the endocrine-disrupting potential of AOH in this model, primarily by limiting intracellular availability. Consequently, the toxicological properties of individual metabolites suggest sulfation serving as a detoxifying step for AOH with respect to ER signaling, and they highlight the importance of integrating toxicokinetic processes – such as cellular uptake and intracellular concentration – with toxicodynamic readouts when evaluating phase II metabolites.

Future investigations should assess whether intracellularly formed AOH-3-S contributes to the estrogenic effects observed after incubation with AOH, whether AOH-3-S undergoes transporter-mediated uptake and/or desulfation in other cell types or tissues, and whether it might exert measurable effects on additional endpoints beyond estrogen receptor signaling. Overall, the obtained results provide a basis for understanding how sulfation modulates the toxicological potential of AOH and offer a relevant contribution to the overall risk assessment of this emerging mycotoxin, while underscoring the value of a combined toxicokinetic– toxicodynamic approach.

## Additional information

### Supporting information

The Supporting Information is available free of charge at “xxx to be inserted at a later stage xxx”.

### Author contributions

All authors have approved the final version of the manuscript. CRediT:

#### CRediT

**Eszter Borsos**: Conceptualization, Methodology, Validation, Formal analysis, Investigation, Data Curation, Writing - Original Draft, Writing - Review & Editing, Visualization, Project administration; **Nick Hetzschold**: Validation, Formal analysis, Investigation, Data Curation, Writing - Review & Editing, Visualization; **Dino Grgic:** Methodology, Validation, Data Curation, Writing - Review & Editing; **Doris Marko**: Conceptualization, Resources, Writing - Review & Editing, Supervision, Funding acquisition; **Elisabeth Varga:** Conceptualization, Methodology, Writing - Review & Editing, Supervision, Project administration.

### Declaration of generative AI and AI-assisted technologies in the manuscript preparation process

During the preparation of this work the authors used ChatGPT (OpenAI) in order to improve readability and language quality. After using this tool, the authors reviewed and edited the content as needed and take full responsibility for the content of the published article.

## Acknowledgements

The authors are grateful to Dr. Georg Aichinger for his valuable support and guidance during the HepG2 incubation experiments. Furthermore, the authors sincerely thank Yannik Sax for conducting preliminary experiments for this study. This project was supported by the University of Veterinary Medicine, Vienna, Core Facility Vet Core/Mass Spectrometry, Veterinärplatz 1, 1210 Vienna, Austria. In addition, we would like to express our gratitude to the Mass Spectrometry Centre (MSC) of the University of Vienna for their technical support.

