## Supplementary Material for "Sulfation Alters Cellular Uptake and Estrogenic Activity of the Foodborne Mycotoxin Alternariol"

[†]Corresponding author: Doris Marko (doris.marko@univie.ac.at)

Table S1: Mass spectrometric parameters of the analytes quantified and semi-quantified via LC-MS/MS. DP – declustering potential, CE – collision energy. Measurements were performed in multiple-reaction-monitoring mode.

| **HepG2 measurements with the TSQ Vantage instrument** | | | | | | |
|---|---|---|---|---|---|---|
| **Analyte** | **Precursor ion** | **S-lens** | **Quantifier ion** | | **Qualifier ion** | |
| | *m/z* | (V) | *m/z* | CE (V) | *m/z* | CE (V) |
| alternariol (AOH) | 257.1 | -70 | 215.1 | -27 | 147.1 | -33 |
| AOH-sulfates | 337.0 | -86 | 256.0 | -34 | 271.0 | -22 |
| | | | | | 228.0 | -42 |
| **Ishikawa measurements with the SCIEX 6500+ instrument *)** | | | | | | |
| **Analyte** | **Precursor ion** | **DP** | **Quantifier ion** | | **Qualifier ion** | |
| | *m/z* | (V) | *m/z* | CE (V) | *m/z* | CE (V) |
| alternariol (AOH) | 256.9 | -120 | 212.9 | -32 | 214.9 | -36 |
| | | | | | 211.9 | -40 |
| AOH-sulfates | 337.0 | -40 | 257.1 | -40 | 213.0 | -40 |

*) The entrance potential was always set to 10 V.

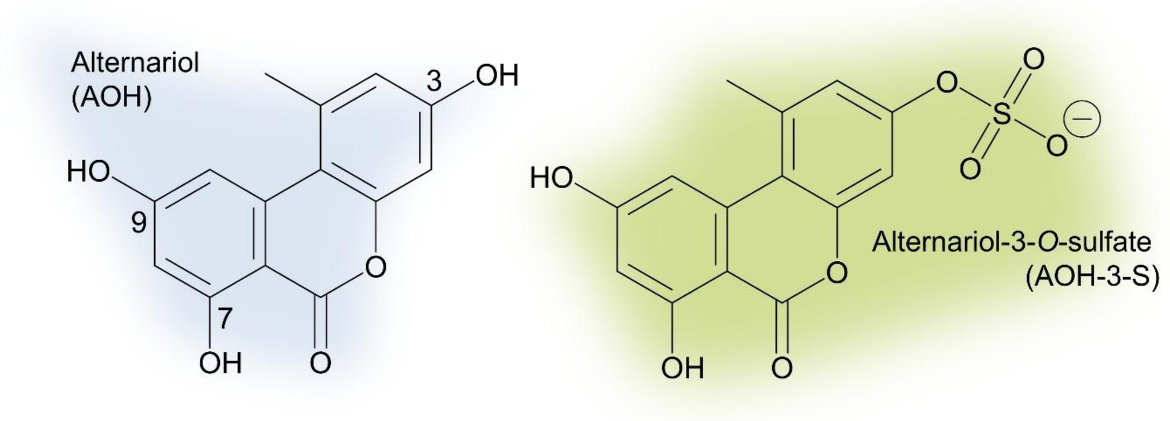


Figure S1: Structure and physical-chemical properties of alternariol (AOH) and alternariol-3-*O*-sulfate (AOH-3-S). Structures drawn with the software ChemDraw (Revvity Signals Software, Inc. Waltham, MA, USA; v. 23.1.2.7.).

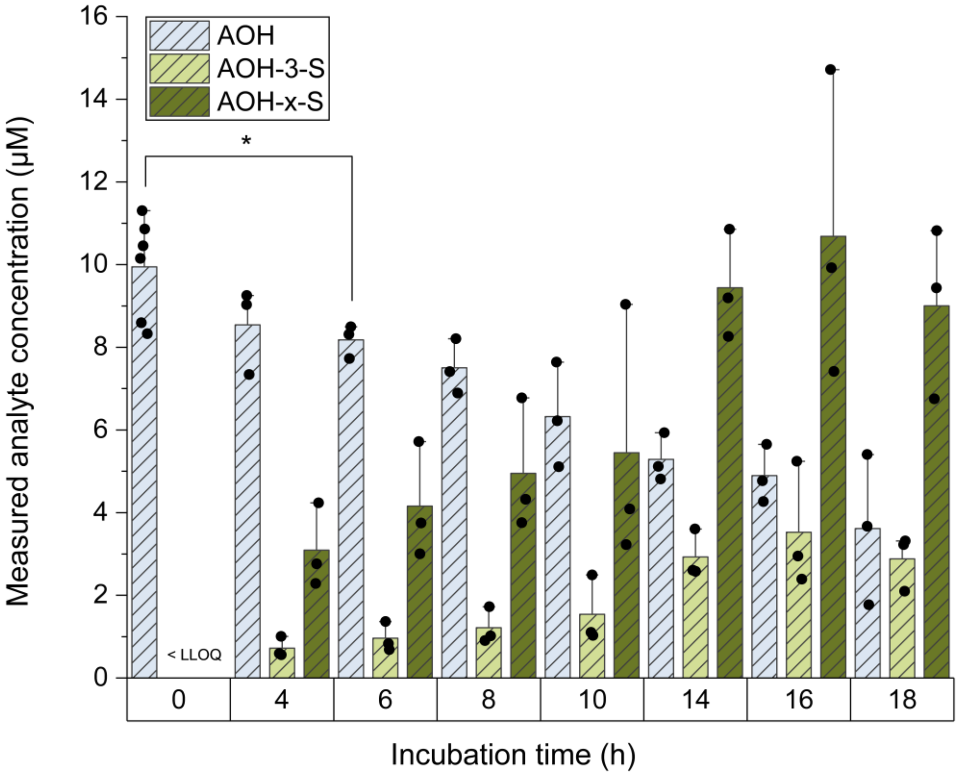


Figure S2: Time-dependent metabolism of 10 μM alternariol (AOH) in the human hepatocarcinoma cell line HepG2 in the absence of fetal bovine serum (FBS) in the incubation medium. Columns represent the means ± SD of three independent biological experiments measured in the cell supernatant. Data points display the mean value of three technical replicates. After testing for normality, one-way ANOVA, followed by Fisher’s LSD posthoc test, was used to detect significant differences, where only the first significant decrease of the parent toxin is marked as follows: n.s. → no significant difference; * → $0.01 < p < 0.05$; ** → $0.001 < p < 0.01$; and *** → $p < 0.001$. LLOQ stands for lower limit of quantitation, which equals to 0.3 μg/L of AOH-sulfates (0.89 nM) in the measured sample. The unannotated alternariol-sulfate (AOH-x-S) was semi-quantified to the reference material of alternariol-3-*O*-sulfate (AOH-3-S) due to the lack of available standard.

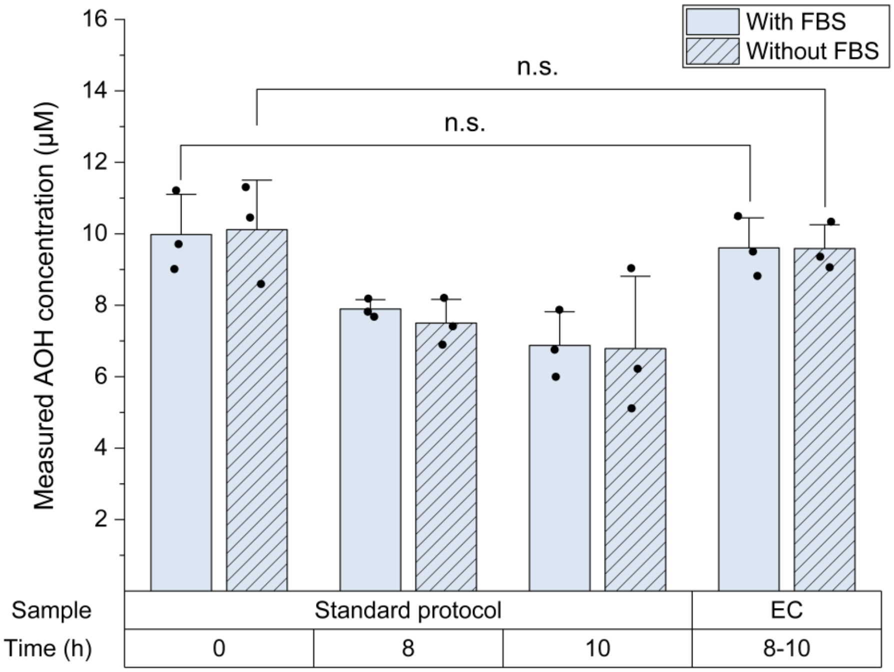


Figure S3: Alternariol (AOH) levels in the medium of HepG2 cells incubated with 10 μM AOH using the standard protocol, compared with the evaporation control (EC; no cells). Bars show means ± SD of three independent biological experiments; points indicate the mean value of three technical replicates within each experiment. After testing for normality, one-way ANOVA, followed by Fisher’s LSD posthoc test, was used to detect significant differences. Significance levels are marked as follows: n.s. → no significant difference; * → $0.01 < p < 0.05$; ** → $0.001 < p < 0.01$; and *** → $p < 0.001$.

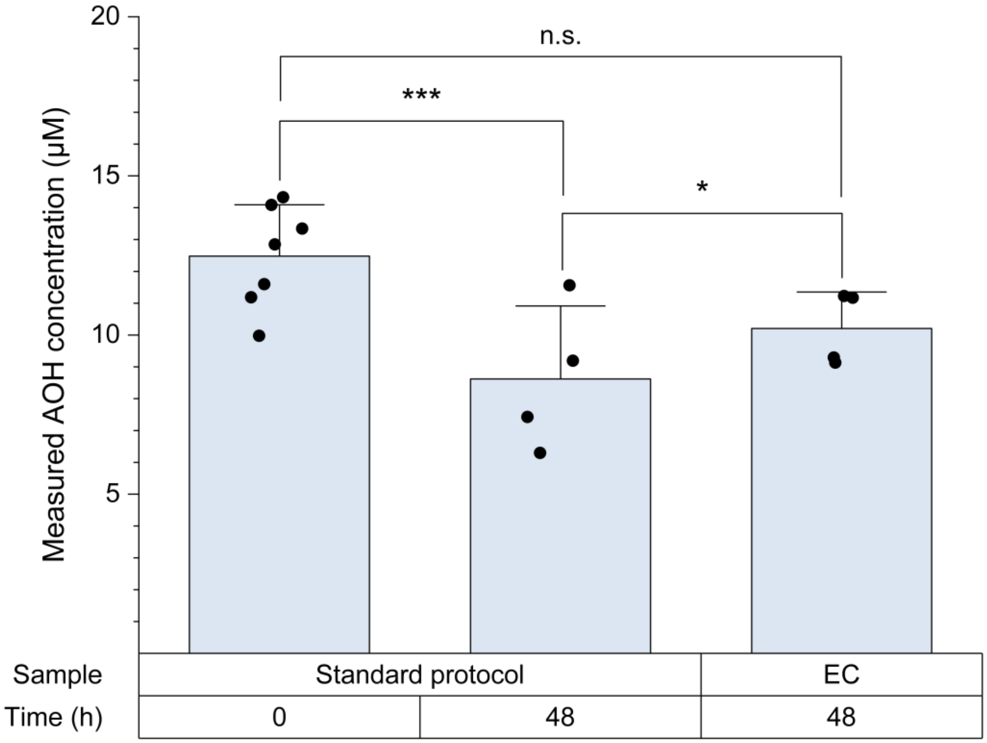


Figure S4: Alternariol (AOH) levels in the medium of Ishikawa cells incubated with 10 µM AOH using the standard protocol, compared with the evaporation control (EC; no cells). Bars show means ± SD of three independent biological experiments. Data points display the value from a sample pooled from three technical replicates. After testing for normality, one-way ANOVA, followed by Fisher’s LSD posthoc test, was used to detect significant differences. Significance levels are marked as follows: n.s. → no significant difference; * → $0.01 < p < 0.05$; ** → $0.001 < p < 0.01$; and *** → $p < 0.001$.

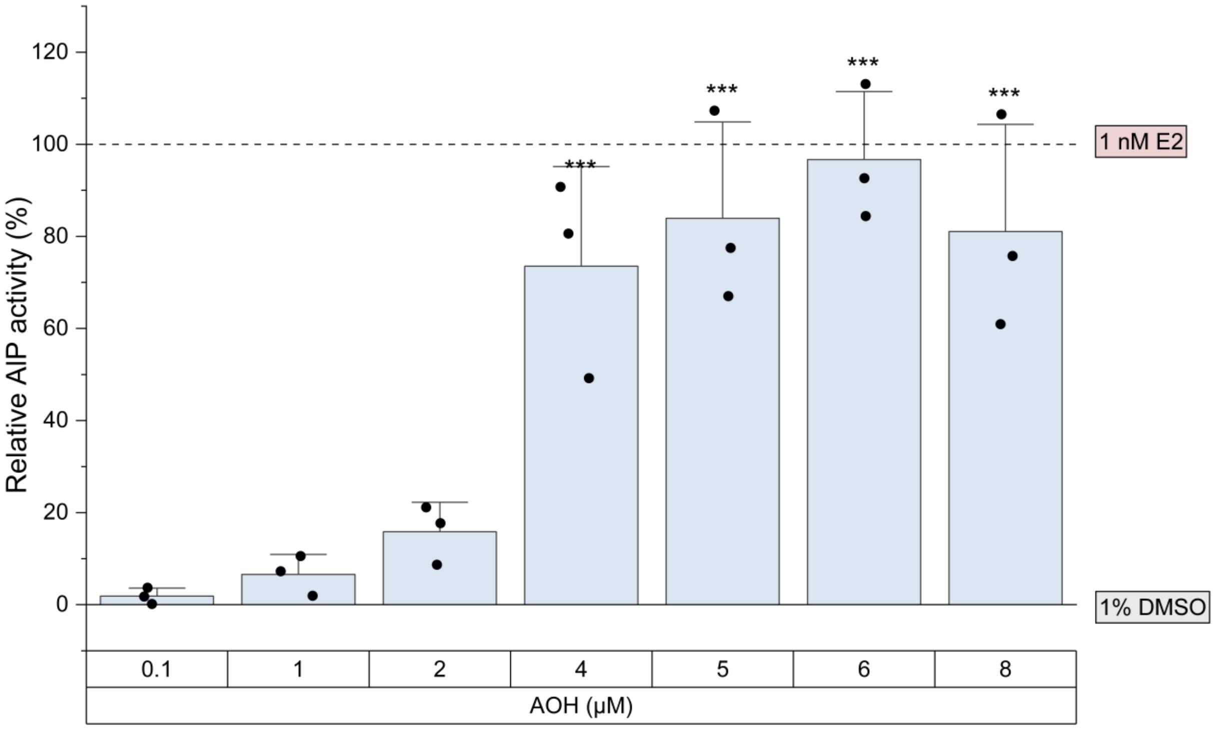


Figure S5: Estrogenic effects of 0.1–8 µM alternariol (AOH) after 48 h incubation in Ishikawa cells, with 1% dimethylsulfoxid (DMSO) as the solvent control and 17β-estradiol (E2, 1 nM) as the positive control, defining 0% and 100% response, respectively. Results are depicted as means ± SD in bar form, with three biological replicates. Data points depict one biological replicate as the mean value of three technical replicates. Outliers identified by the Nalimov outlier test were excluded. After testing normality, one-way ANOVA followed by Fisher’s LSD posthoc test, was used to detect significant differences between the solvent control and condition and indicated as follows: n.s. → no significant difference; * → $0.01 < p < 0.05$; ** → $0.001 < p < 0.01$; and *** → $p < 0.001$.

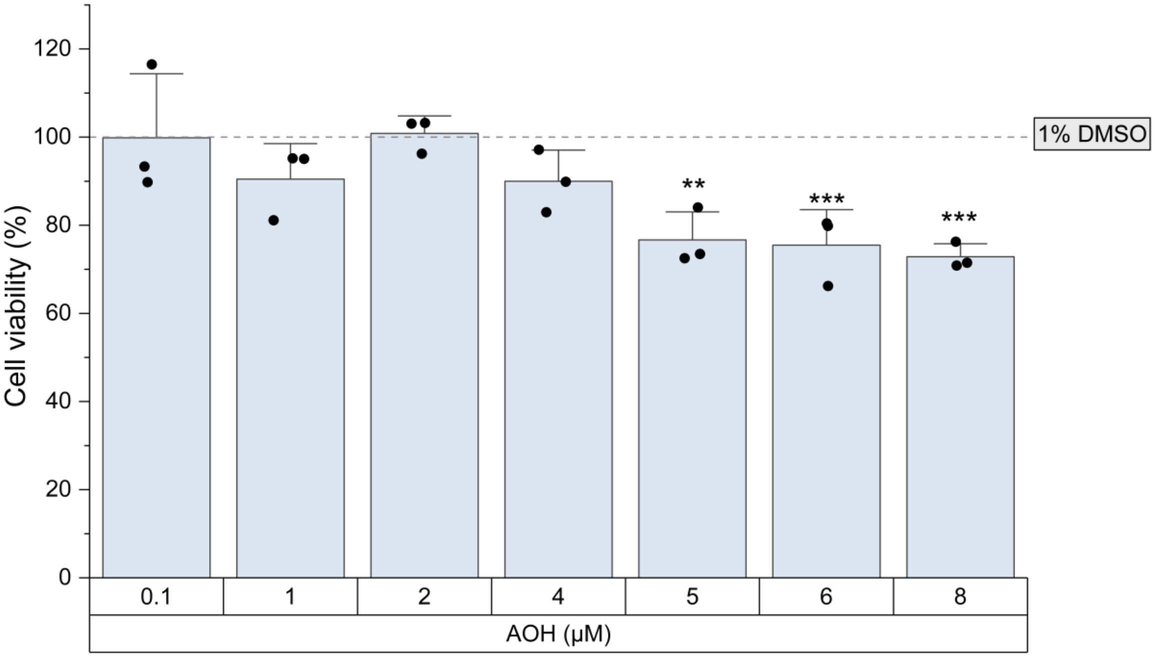


Figure S6: Cell viability of Ishikawa cells measured as metabolic activity using the CellTiter-Blue® (CTB) assay after 48 h incubation with 0.1–8 µM alternariol (AOH). Values were normalized to the 1% dimethylsulfoxid (DMSO) solvent control, defined as 100%. Results are depicted as means ± SD in bar form, with three biological replicates. Data points represent each biological replicate, plotted as the mean value of three technical replicates. Outliers identified by the Nalimov outlier test were excluded. After testing normality, one-way ANOVA followed by Fisher’s LSD posthoc test, was used to detect significant differences between the solvent control and condition and indicated as follows: n.s. → no significant difference; * → $0.01 < p < 0.05$; ** → $0.001 < p < 0.01$; and *** → $p < 0.001$.

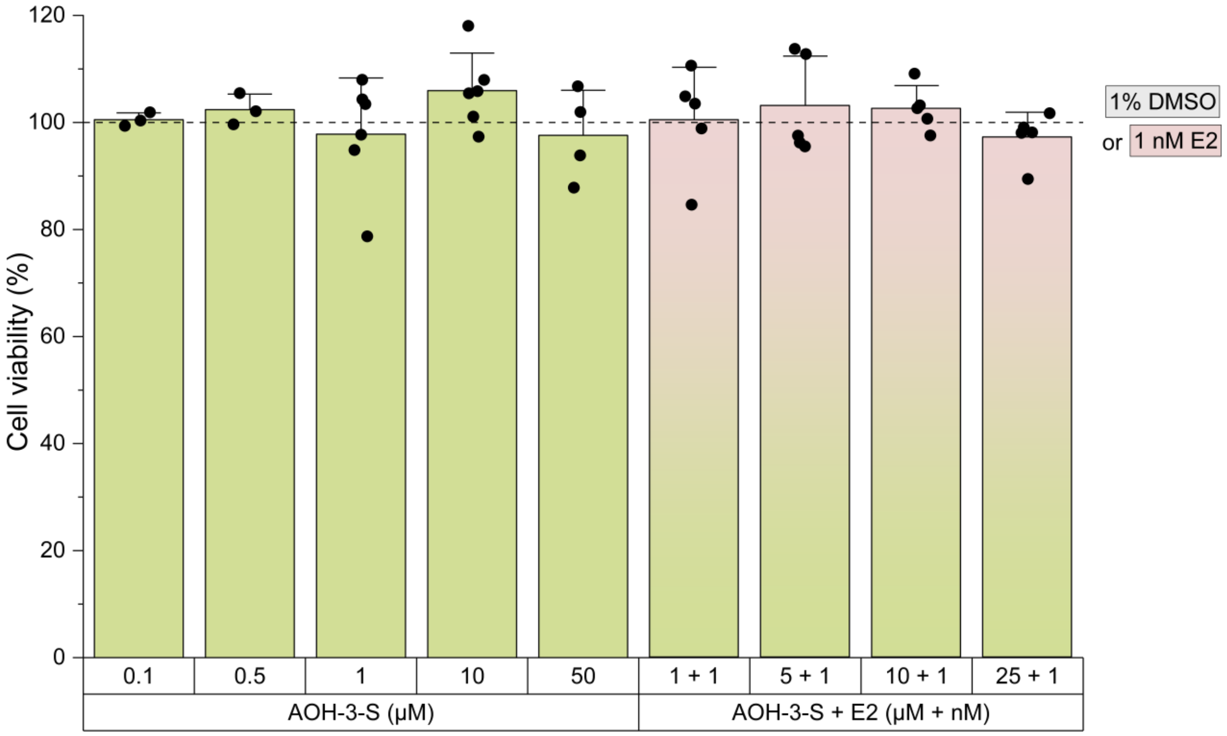


Figure S7: Cell viability of Ishikawa cells measured as metabolic activity using the CellTiter-Blue® (CTB) assay after 48 h incubation with 0.1–50 µM alternariol-3-*O*-sulfate (AOH-3-S). Values were normalized to the 1% dimethylsulfoxid (DMSO) solvent control (for single incubation with AOH-3-S) or 1 nM 17β-estradiol (E2) (for co-incubation with E2), defined as 100%. Results are depicted as means ± SD in bar form, with at least three biological replicates. Data points represent each biological replicate, plotted as the mean value of three technical replicates. Outliers identified by the Nalimov outlier test were excluded. After testing normality, one-way ANOVA followed by Fisher’s LSD posthoc test, was used to detect significant differences between the respective control and condition and indicated as follows: n.s. → no significant difference; * → $0.01 < p < 0.05$; ** → $0.001 < p < 0.01$; and *** → $p < 0.001$.

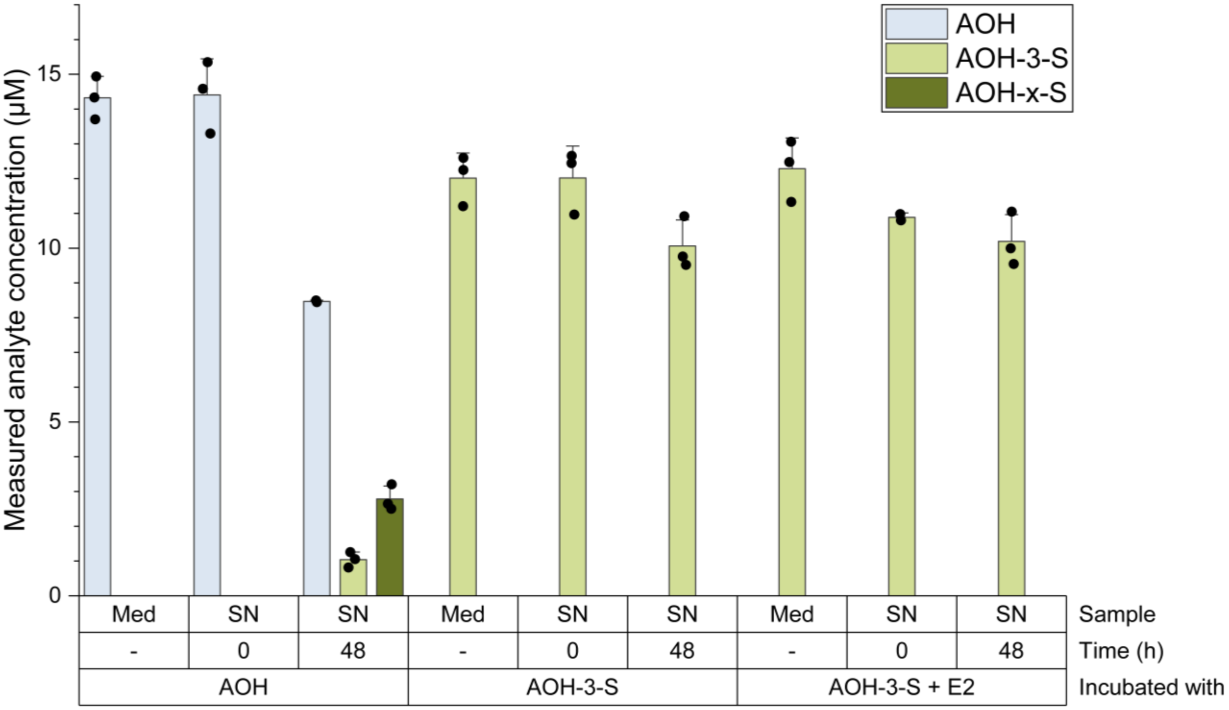



Figure S8: Measured concentrations of alternariol (AOH) and its sulfates (AOH-3-S and AOH-x-S) in the treatment medium (Med) and cell supernatant (SN) of Ishikawa cells after the treatment with 10 µM AOH, 10 µM AOH-3-S, as well as the coincubation of 10 µM AOH-3-S and 1 nM 17β-estradiol (E2) for 0 or 48 h. Each bar represents the average of three biological replicates; outliers were excluded with the Nalimov test. Graphs left empty refer to analytes below the lower limit of quantitation (LLOQ), which equals to 0.3 µg/L of AOH (1.2 nM) or AOH-sulfates (0.89 nM) in the measured sample. The unannotated alternariol-sulfate (AOH-x-S) was semi-quantified to the reference material of alternariol-3-*O*-sulfate (AOH-3-S) due to the lack of available standard.
